# Myeloid and oligodendrocyte contributions to a prefrontal expression pattern associated with schizophrenia

**DOI:** 10.64898/2026.12.13.773645

**Authors:** Yusuke Iino

## Abstract

Prefrontal excitatory neurons and astrocytes share a synaptic expression program implicated in schizophrenia. Which other cell classes vary together across individuals, and does the pattern differ by diagnosis across brain banks? I applied single-cell interpretable tensor decomposition to six cell classes in dorsolateral prefrontal cortex from 153 Human Brain Collection Core (HBCC) donors (37 with schizophrenia, 43 with bipolar I disorder and 73 controls). Of five factors learned without diagnostic labels, one (F2) differed among groups (*q* = 0.0035). Myeloid cells and mature oligodendrocytes accounted for the largest shares of squared F2 loadings. In HBCC, lower F2 tracked higher myeloid interferon-γ-response and oligodendrocyte translation-related transcript scores after excluding all fitted genes. I applied the same scoring rule to three external prefrontal samples. Myeloid and oligodendrocyte scores covaried after adjustment for diagnosis, age, sex and postmortem interval in Sydney and at Mount Sinai (partial Spearman ρ = 0.60 and 0.40). The McLean estimate was imprecise (ρ = 0.14). Across four banks (117 cases and 152 controls), the fixed-effect schizophrenia–control difference was −0.42 HBCC standard deviations (95% CI −0.62 to −0.22). Excluding HBCC gave −0.29 (−0.54 to −0.05). Estimates varied across banks (I^2^ = 68%). Random-effects intervals included zero with and without HBCC. In 115 external donors with tissue pH measurements, the difference shifted from −0.37 to −0.01 (−0.31 to 0.29) after adjustment for pH and sequencing depth. Mature oligodendrocytes contributed to a multicellular expression pattern whose association with schizophrenia varied across samples and adjustment models.

## 1. Introduction

Prefrontal excitatory neurons show extensive transcriptional differences in schizophrenia, particularly in synaptic and neurodevelopmental genes (Ruzicka et al., 2024). Group averages leave an important question unresolved. When expression differs in two cell classes, do those differences occur in the same people? Different subgroups of donors can account for each change, and distinct sets of genes in two classes can vary together across individuals.

The synaptic neuron and astrocyte program (SNAP) illustrates such coordination. Across seven prefrontal cell classes, Ling et al. (2024) found that donors with lower neuronal expression of synaptic genes also showed lower astrocytic expression of genes linked to synaptic support and cholesterol synthesis. SNAP expression was lower on average in schizophrenia. Coexpression networks also implicate neuronal and oligodendroglial functions (Radulescu et al., 2026). Which other cell classes share a donor-level pattern of prefrontal expression associated with schizophrenia?

Single-cell interpretable tensor decomposition (scITD) addresses this question by retaining the donor, gene and cell-class dimensions of single-nucleus data (Mitchel et al., 2025). Each factor has a score for each donor and a weight for each gene in each class. Two cell classes can therefore contribute different genes to the same pattern, which can be estimated before consulting diagnostic labels.

I first asked which cell classes contributed most to a prefrontal expression pattern associated with diagnosis in the Human Brain Collection Core (HBCC) sample from PsychAD. I characterized the transcripts underlying this pattern and examined its relationships to SNAP and tissue pH. I then applied the same scoring rule to other prefrontal samples. Do the leading cell classes vary together across donors, and does the overall score differ between schizophrenia and controls? A sample can show one association without the other.

## 2. Materials and methods

I used ChatGPT (OpenAI, Codex) to assist with writing and running analysis and plotting code. Figures were generated from numerical data.

### 2.1. Donors and single-nucleus expression profiles

I analyzed single-nucleus RNA sequencing data from dorsolateral prefrontal cortex (DLPFC) in the National Institute of Mental Health HBCC collection in PsychAD (Fullard et al., 2025). Eligible donors were aged 21–83 years, had recorded age, sex and postmortem interval (PMI), and had a source diagnosis of schizophrenia or bipolar I disorder or were controls. I excluded overlapping primary diagnoses and schizoaffective disorder. To reconstruct the HBCC analysis sample, I required at least 20 astrocyte nuclei and 20 nuclei in the upper-layer EN_L2_3_IT subclass before applying the six-class threshold. I summed unique molecular identifier (UMI) counts by donor and class and required at least 20 nuclei per donor in each of six classes: excitatory neurons, inhibitory neurons, astrocytes, mature oligodendrocytes, oligodendrocyte precursor cells and myeloid cells. The myeloid class pooled microglia and perivascular macrophages. Of 42 schizophrenia, 49 bipolar and 75 control donors, 37, 43 and 73, respectively, met the threshold.

### 2.2. Factor estimation and internal stability

I used scITD v1.0.4 (revision 7ee482a; Mitchel et al., 2025). Within each donor and class, I divided gene counts by total UMIs across measured genes and applied log(1 + 10,000 × proportion). The prespecified annotation panel comprised 14,212 unambiguous protein-coding HGNC symbols shared by the PsychAD, brainSCOPE and GSE254569 feature dictionaries. This mapping used gene names only. In HBCC, I selected up to 500 panel genes per class with the highest normalized variance above one. Their union yielded a 153-donor × 1,706-gene × 6-class tensor. Within each gene and class, I standardized expression using the HBCC mean and standard deviation (SD) and multiplied by the square root of its scITD normalized variance. Constant features contributed zero.

I used Tucker decomposition with the scITD hybrid rotation. To choose ranks, I shuffled donor labels independently for each gene and class to generate 20 null tensors. The elbow of cumulative excess variance over their median singular spectrum selected five donor and nine gene dimensions. I retained all six cell-class dimensions, ordered factors by explained variance and oriented each so its largest absolute gene-by-class loading was positive. Gene selection, rank selection, fitting and orientation used no diagnostic labels. In ten random subsamples of 130 donors without replacement, I refitted the decomposition with fixed preprocessing and ranks, matched factors one-to-one by maximum total absolute Pearson correlation with original donor scores, and compared scores and signed loadings.

### 2.3. Diagnosis and tissue pH

For each factor, expressed in HBCC SD units, I fitted a linear model with age at death, recorded sex, PMI and two diagnosis indicators (reference, controls). I tested the indicators jointly using two-degree-of-freedom Wald F tests with HC3 standard errors (MacKinnon and White, 1985) and Benjamini–Hochberg false discovery rate correction (Benjamini and Hochberg, 1995) across five factors. Four planned contrasts per factor compared schizophrenia with controls, bipolar disorder with controls, schizophrenia with bipolar disorder, and the equally weighted case groups with controls. I report nominal two-sided 95% t intervals conditional on the fitted scores and adjusted P values (q) across all 20 contrasts. A separate conjunction test assessed same-direction differences in both case groups, allowing either direction and correcting across factors. I selected F2 for characterization after the omnibus tests.

Sensitivity models added tissue pH, sequencing covariates (log total nuclei and log mean UMIs per nucleus across classes), or both. I also examined donors with concordant source and PsychAD Tier 1 diagnoses (Lee et al., 2026) and used preparation-family fixed effects in families with multiple diagnostic groups, retaining the original test families. The clinical and technical screen related six variables to the five factors, with adjustment for 30 tests and effects per SD of continuous predictors. For tissue pH, I estimated associations conditional on diagnosis, age, sex and PMI. A follow-up analysis of frozen projected scores used the change per 0.1 pH unit in all donors and in controls, adjusting for age, sex and PMI in both models.

### 2.4. Cell-class contributions and gene-set annotation

I ranked classes by their shares of squared gene loadings. For each of the two leading classes, I summed the products of signed loadings and transformed donor expression. I correlated their ranked scores after residualizing on ranked age and PMI, sex and diagnosis. Technical sensitivity models added class-specific nuclear yield, UMIs per nucleus and available tissue-quality measures. I first estimated these correlations in the fitting cohort. Section 2.6 describes their evaluation in other samples. To annotate loadings, I compared within-class ranks for modeled members of each MSigDB Hallmark or Reactome set (2025.1.Hs; Liberzon et al., 2015; Milacic et al., 2024) with those for remaining genes. Sets required 10–853 members. I report signed rank-biserial effects and exploratory gene-label P values corrected over sets, classes and factors, recognizing dependence among coexpressed genes.

For F2, I also tested Gene Ontology Biological Process sets (MSigDB 2025.1.Hs), using the same size criteria and correcting over 9,528 set-by-class tests. I then scored five exploratory pathways using genes with at least one count per million in at least 20% of donors: myeloid interferon-γ response, inflammatory response and complement, and oligodendrocyte translation and neuronal ensheathment. I averaged standardized log-normalized expression and standardized each score across donors. I estimated schizophrenia–control differences with clinical covariates, with and without pH, correcting over five scores per model. I correlated scores with frozen F2, then repeated the correlations after excluding all 1,706 fitted genes. For these correlations, 5,000 diagnosis-stratified donor bootstrap samples provided percentile intervals conditional on the fitted scores (Tables S7 and S8). For the direct correlation between myeloid interferon-response and oligodendrocyte translation scores, I excluded the fitted genes, used 10,000 stratified bootstrap samples, and also examined the schizophrenia subgroup (Table S10).

### 2.5. Comparison with the synaptic neuron and astrocyte program

I projected signed neuronal (SNAP-n) and astrocytic (SNAP-a) weights from Ling et al. (2024, Supplementary Tables 7 and 6) into HBCC pseudobulks, retaining the original orientation and genes detectable in the discovery series. I used EN_L3_5_IT_3 neurons as a proxy for layer 5 intratelencephalic neurons and astrocytes for SNAP-a, each requiring at least 20 nuclei per donor. I multiplied whole-library log_2_(CPM + 1) expression by the signed weights, summed across genes, and divided by the sum of absolute retained weights. I repeated the projections after removing all 1,706 factor genes. I estimated partial Spearman correlations with frozen F2 adjusting for diagnosis, age, sex and PMI, with Holm correction across both tests and percentile intervals from 2,000 diagnosis-stratified donor bootstrap samples. Table S9 covers technical adjustments, a broader neuronal definition and a myeloid–oligodendrocyte F2 score. I compared the schizophrenia–control coefficient before and after adding both SNAP scores in the same donors, refitting both models in each of 10,000 diagnosis-stratified bootstrap samples. For each SNAP score, its contribution to the coefficient change equaled the negative product of its adjusted schizophrenia–control contrast and its partial slope in the joint F2 model (Table S10).

### 2.6. External evaluation of the expression pattern

I applied the HBCC scoring rule to orbitofrontal cortex from the New South Wales Brain Tissue Resource Centre in Sydney (Brodmann area 11, GSE254569, Fröhlich et al., 2024) and to two brainSCOPE collections (Emani et al., 2024, Ruzicka et al., 2024). These comprised prefrontal tissue from Mount Sinai (CMC, areas 9, 10 or 46) and frontopolar tissue from McLean Hospital (SZBDMulti-Seq, area 10). I treated the banks as distinct samples. I did not verify donor independence across banks by genotype.

I restricted the cross-bank comparison to schizophrenia and controls to estimate the same contrast in every bank. I required age, sex, PMI and at least 20 nuclei in each of the six classes. I retained the original HBCC sample and the Sydney age window of 21–83 years. For the expanded US samples I used all available ages, coding ages reported as 89 or older as 89. Table S11 describes the cohorts and exclusions. I had previously examined a smaller McLean sample and the Sydney series with bipolar donors included. These results are reported separately in Table S12. The expanded McLean sample replaced the earlier sample in all pooled comparisons.

I retained the 1,706 genes, cell-class mapping, preprocessing coefficients, projection, sign and score unit from HBCC. After normalization by the full class library, I projected expression without refitting or rescaling within a new bank. I applied the projection to HBCC as well. In the external datasets, the microglial label provided the closest match to the pooled HBCC myeloid class. I estimated schizophrenia–control differences by bank using age, sex, PMI and HC3 standard errors. Separate sensitivity analyses addressed sequencing depth, tissue pH, RNA integrity and top-coded ages where available.

I selected the two classes with the largest shares of squared F2 loadings in HBCC. For each class, I calculated a separate score using signed loadings. Within each bank I estimated partial Spearman correlations adjusted for diagnosis, age, sex and PMI. I resampled donors within diagnosis 5,000 times and recomputed ranks and covariate adjustment for percentile intervals. Technical models added class-specific nuclear yield and mean UMIs per nucleus, with pH and RNA integrity where available. The pathway and SNAP results in Tables S7–S10 refer to HBCC.

To distinguish factor composition from the diagnostic contrast, I also separated the frozen F2 projection into its six additive cell-class terms. I fitted the same clinical model to each term on the original HBCC scale. By linearity, the six coefficients sum to the overall schizophrenia–control coefficient. This descriptive calculation uses the projection coefficients, whereas the correlations use the signed loadings.

### 2.7. Synthesis of schizophrenia–control differences

I used inverse-variance fixed-effect meta-analysis to summarize the precision-weighted mean difference in the samples studied (Rice et al., 2018). I estimated this mean across all four banks and separately across the three external banks. Only the latter excludes the data that identified F2. I calculated Cochran’s Q and I^2^, omitted each bank in turn and examined the two external US banks together. These analyses were exploratory and conditional on the learned scoring rule. P values and intervals for these comparisons are nominal and do not account for selection of F2.

To assess uncertainty about the mean difference across settings, I estimated between-bank variance by restricted maximum likelihood (REML). I report normal and modified Hartung–Knapp intervals. The latter use a t distribution with k − 1 degrees of freedom for k banks and a residual variance multiplier bounded below by one (Röver et al., 2015).

In a post hoc sensitivity analysis I restricted each bank to donors with measured pH and compared four models in the same donors. I added pH, sequencing depth (Section 2.3) or both to the clinical model and recomputed inverse-variance weights for each model. I combined Sydney and Mount Sinai, then added HBCC. McLean lacked pH measurements.

### 2.8. Additional prefrontal series from the same tissue resource

After examining the four-bank results, I evaluated a fifth dataset from area 46 (Ling et al., 2024). This series and the McLean series share the Harvard Brain Tissue Resource Center. I excluded candidate overlaps listed by Gemma and required the same six classes and clinical covariates (Table S15). I mapped unambiguous previous gene symbols and set unavailable features to the HBCC mean for that gene and class. I retained the original projection and scaling. I added the series to the synthesis and then repeated the analysis after removing McLean, each time with and without HBCC. These post hoc analyses were kept separate because donor overlap could not be fully excluded and gene coverage differed.

## 3. Results

### 3.1. One of five expression factors differed among diagnostic groups

The 153 eligible HBCC donors contributed to all six classes (Table 1 and Table S1). Five factors explained 32.19% of variance in the transformed tensor; F2 explained 5.92%. Across ten subsamples, the median absolute correlation of refitted F2 with the full-sample score was 0.961, and the corresponding median for matched loadings was 0.967 (Table S6).

**Table 1.**
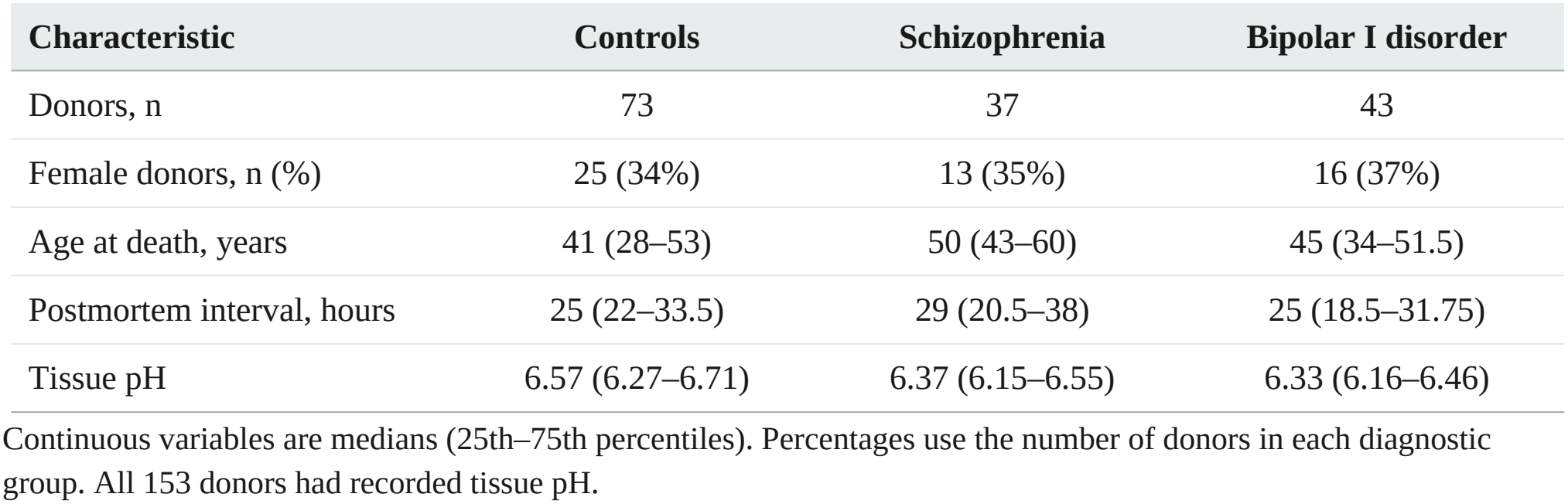
Donor characteristics in the HBCC cohort.

F2 was the only factor associated with diagnosis after correction over all five tests (Wald F(2, 147) = 7.62, p = 0.00071, *q* = 0.0035). With age at death, recorded sex, and postmortem interval held constant, donors with schizophrenia scored 0.67 HBCC standard deviations (SD) lower than controls (95% CI −1.02 to −0.32, *q* = 0.0043). Donors with bipolar I disorder also scored lower on average (−0.40 SD, 95% CI −0.78 to −0.01), but this contrast had *q* = 0.283 after correction over 20 contrasts. The direct schizophrenia–bipolar comparison was −0.28 SD (95% CI −0.71 to 0.16, *q* = 0.524). The equally weighted average of the two case groups differed from controls by −0.53 SD (95% CI −0.83 to −0.24, *q* = 0.0049). A test requiring a same-direction association in each disorder gave *q* = 0.212. Thus, the schizophrenia–control contrast provides the clearest evidence for the group association (Figure 1 and Table S2).

**Figure 1.**
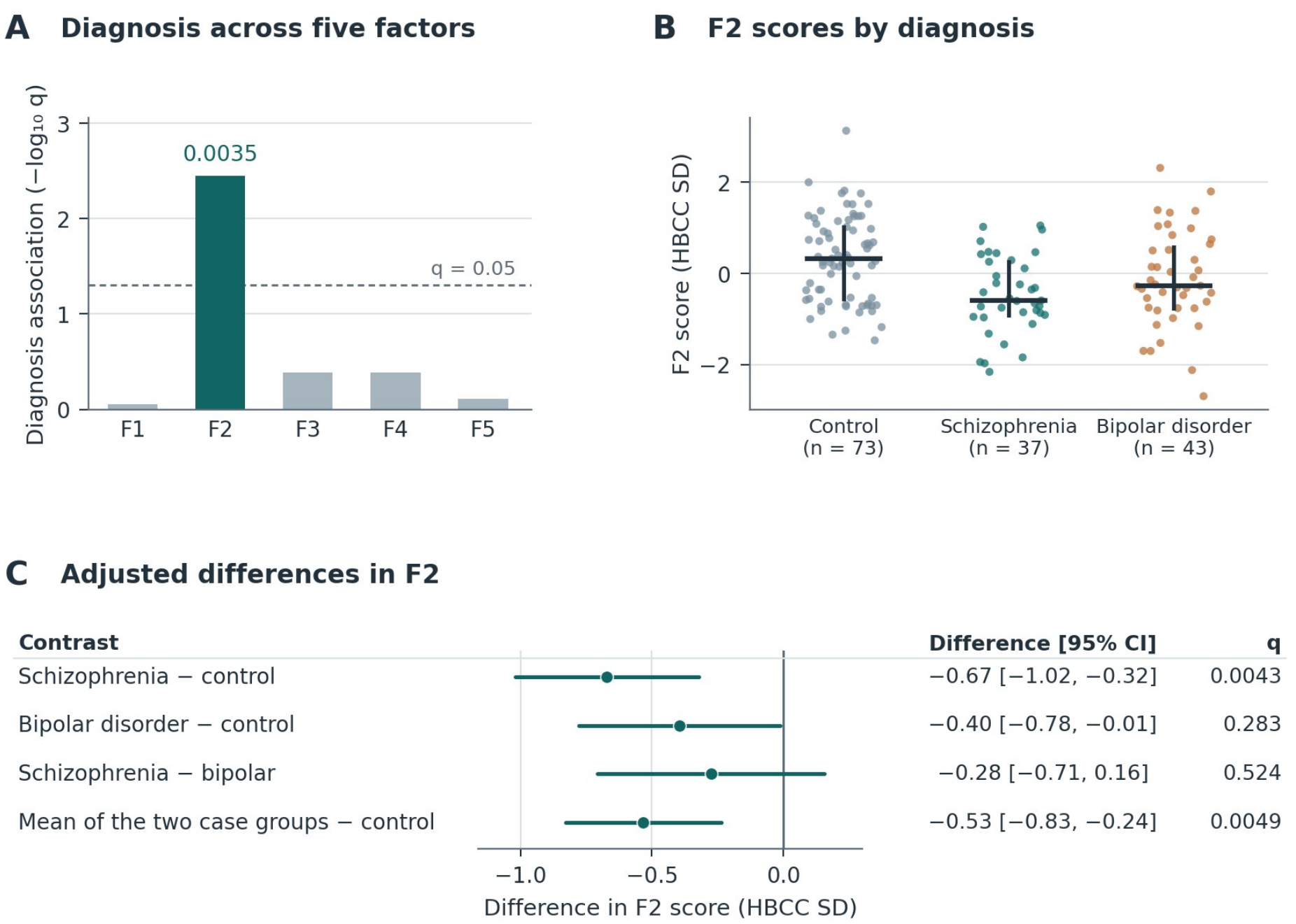
Expression factor F2 is lower in schizophrenia than in controls in the Human Brain Collection Core. (A) Association between each of the five expression factors and diagnosis among 153 dorsolateral prefrontal cortex donors. The two-degree-of-freedom Wald tests adjust for age, sex and postmortem interval and use HC3 standard errors. The dashed line marks a Benjamini–Hochberg q value of 0.05 across the five factors. (B) Each point is one donor’s unadjusted F2 score, centered on the HBCC mean and expressed in HBCC standard deviations. Horizontal lines mark group medians and vertical lines span the interquartile range. (C) Four prespecified contrasts for F2 from the same clinical model. Points are adjusted mean differences in HBCC standard deviations. Lines show two-sided 95% confidence intervals conditional on the fitted scores. The final contrast weights schizophrenia and bipolar disorder equally. Contrast q values were adjusted across five factors and four contrasts (20 tests).

### 3.2. Myeloid and oligodendrocyte expression scores covaried across donors

Myeloid cells and mature oligodendrocytes accounted for 27.0% and 24.1% of squared F2 loadings, respectively, followed by astrocytes (21.6%). Excitatory neurons accounted for 9.2% of F2 loadings and 60.4% of F5 loadings; F5 showed little association with diagnosis (q = 0.777; Tables S2 and S4). Separate myeloid and oligodendrocyte F2 scores correlated across donors after adjustment for diagnosis, age, sex and PMI (partial Spearman ρ = 0.789), including after further adjustment for pH, nuclear yield and counts per nucleus (ρ = 0.743; Figure 2 and Table S4).

**Figure 2.**
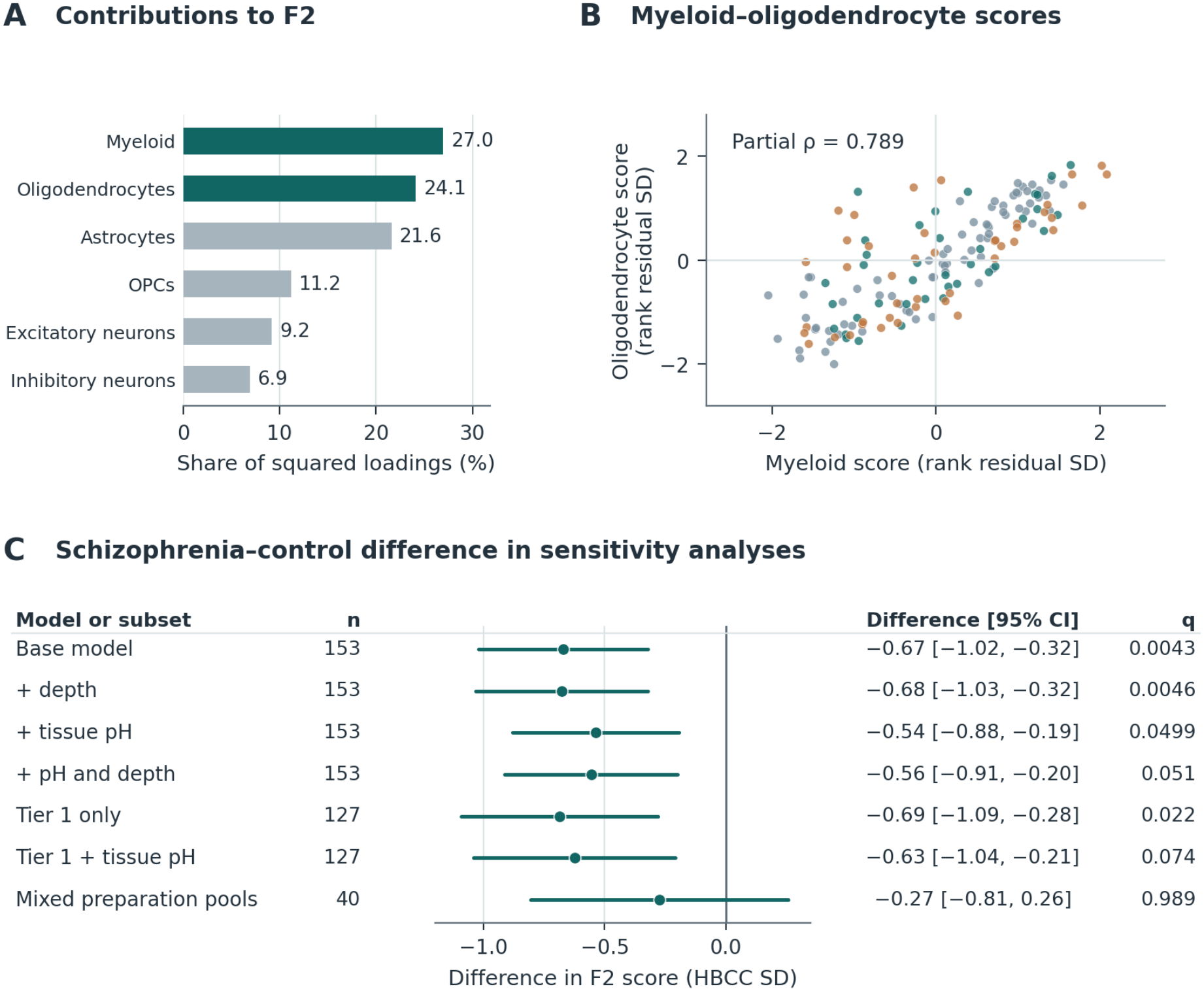
Cellular contributions to F2 and sensitivity of the schizophrenia–control difference to tissue pH and donor selection. (A) Contribution of each cell class to the sum of squared F2 gene loadings across all six classes. The myeloid class includes microglia and perivascular macrophages. OPCs are oligodendrocyte precursor cells. (B) Each point pairs the F2 scores computed separately for one donor’s myeloid cells and mature oligodendrocytes. Class scores were ranked, residualized against ranked age and postmortem interval, sex, and diagnosis indicators, and standardized for display. Colors denote controls (gray), schizophrenia (teal) and bipolar disorder (ochre). The coefficient is the partial Spearman correlation across donors. (C) Adjusted schizophrenia–control differences in F2 and conditional 95% confidence intervals. The base model adjusts for age, sex and postmortem interval. Additional adjustments include tissue pH and sequencing depth (log total nuclei and log UMIs per nucleus). Tier 1 retains donors whose original diagnosis agrees with the published Tier 1 classification. The mixed-pool analysis adds preparation-family fixed effects and includes the 40 donors in 19 families containing more than one diagnosis. Each row uses Benjamini–Hochberg correction over five factors and four contrasts within that model. Sample size is the total across all three diagnostic groups.

Which transcripts characterize a lower F2 score? Within the fitted factor, a negative gene loading means that the gene contributes more positively to reconstructed expression as the donor score falls. In myeloid cells, 48 of 60 modeled Hallmark interferon-γ-response genes and 44 of 58 inflammatory-response genes had negative loadings. These included *IFITM3* in the former set and *TLR2* and *IL1B* in the latter. In mature oligodendrocytes, all 53 modeled members of the Reactome translation elongation set had negative loadings, including *RPS25* and *RPL10* (Figure 3 and Table S5). GO analysis likewise placed the type II interferon response toward the negative end in myeloid cells (23 of 25 genes) and cytoplasmic translation toward that end in oligodendrocytes (54 of 54). Synaptic signaling genes were concentrated at the positive end in both classes. The oligodendrocyte loadings showed little enrichment for ensheathment of neurons (22 of 159 reference genes represented, rank-biserial effect 0.01, q = 0.96). Only two modeled genes belonged to the narrower myelin maintenance set, below the threshold for testing (Table S8).

**Figure 3.**
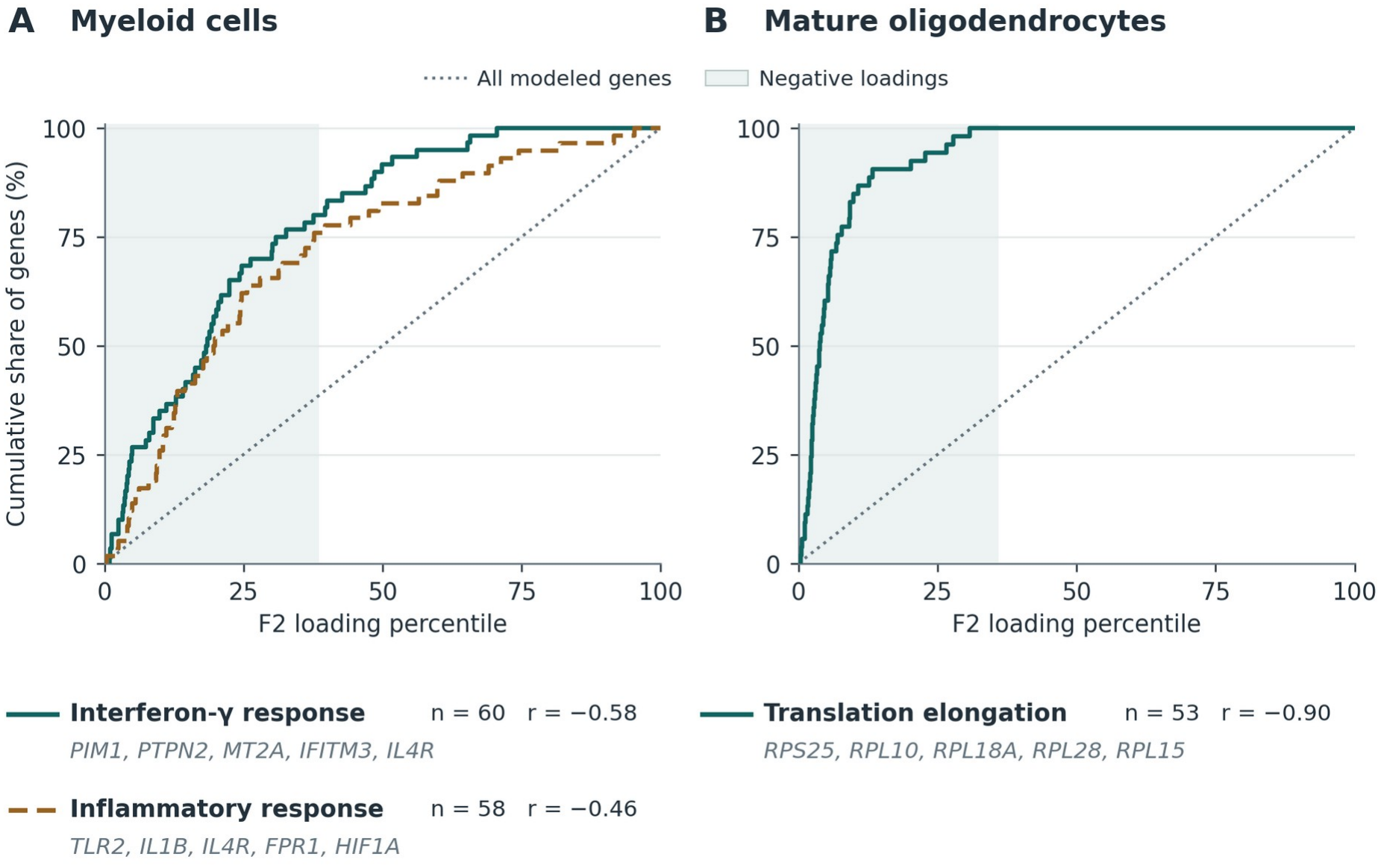
Immune-response and ribosomal genes at the lower end of F2 in myeloid cells and mature oligodendrocytes. Genes are ordered by signed F2 loading within each cell class, from most negative (0th percentile) to most positive (100th percentile). Curves give the cumulative percentage of each gene set up to that loading percentile. The dotted line represents all 1,706 modeled genes. Shading marks negative loadings, for which a lower donor score corresponds to a higher fitted expression contribution from F2. (A) Hallmark interferon-γ response and inflammatory response in myeloid cells. (B) Reactome eukaryotic translation elongation in mature oligodendrocytes. All 53 modeled members of the elongation set had negative loadings, and all 53 also belonged to the Reactome cellular response to starvation set. Each label gives the number of modeled members (n), the rank-biserial effect relative to the remaining genes (r), and the five set members with the most negative loadings. These annotations describe F2 in HBCC and do not estimate pathway activity or within-gene case–control differences.

I next asked whether a donor with a lower F2 score also had higher expression of pathway genes measured outside the factor. After excluding all 1,706 genes used to fit F2, lower scores still tracked higher myeloid interferon-γ-response expression (121 genes, partial ρ = −0.52, 95% CI −0.65 to −0.38) and higher oligodendrocyte translation-related expression (215 genes, ρ = −0.30, 95% CI −0.45 to −0.14) after adjustment for diagnosis, age, sex, postmortem interval, and tissue pH. The corresponding correlation with the oligodendrocyte ensheathment score was positive (ρ = 0.31). For the full expressed sets, the largest schizophrenia–control difference was in the myeloid interferon-γ-response score (+0.61 SD, 95% CI 0.12 to 1.09, q = 0.073 across five tests). None of the five pathway scores met the corrected threshold for a case–control difference (Table S7). The two pathway scores also covaried directly across the 153 donors after excluding the factor genes and adjusting for diagnosis, age, sex, PMI, and pH (partial ρ = 0.41, 95% CI 0.27 to 0.53). Removing WARS1, the only gene shared by the two readouts, gave a similar estimate (ρ = 0.41, 95% CI 0.26 to 0.53). Within the 37 donors with schizophrenia, the estimate was imprecise (ρ = 0.07, 95% CI −0.32 to 0.41; Table S10).

### 3.3. Comparison with the neuronal and astrocytic components of SNAP

Unadjusted F2 correlations were 0.28 with SNAP-n and 0.17 with SNAP-a. After accounting for diagnosis, age, sex, and PMI, the correlations were 0.12 for SNAP-n (95% CI −0.08 to 0.28, n = 143) and 0.08 for SNAP-a (95% CI −0.09 to 0.24, n = 153; Holm-adjusted P = 0.36 for each). Recalculating SNAP after excluding every gene used in F2 gave correlations of 0.08 with SNAP-n and 0.09 with SNAP-a. A readout restricted to the myeloid and oligodendrocyte contributions to F2 showed a modest association with SNAP-a (ρ = 0.17, nominal 95% CI −0.001 to 0.32) and little association with SNAP-n (ρ = −0.02).

Ten of the 153 donors had fewer than 20 nuclei in the excitatory subtype used for SNAP-n. All donors qualified for SNAP-a. Among the 143 with both scores (34 schizophrenia, 41 bipolar, 68 controls), the schizophrenia–control F2 difference was −0.64 SD (95% CI −1.00 to −0.29) before adding SNAP and −0.41 SD (−0.80 to −0.03) after adding both projections. With tissue pH in both models, the corresponding estimates were −0.53 SD (−0.89 to −0.16) and −0.25 SD (−0.65 to 0.14). The paired change toward zero was 0.272 SD (95% bootstrap CI 0.095 to 0.464). In a descriptive decomposition, the terms for SNAP-n and SNAP-a contributed 0.211 and 0.061 SD, respectively, to this change (Tables S9 and S10). The two SNAP projections themselves showed little adjusted correlation in HBCC (ρ = −0.08, 95% CI −0.27 to 0.10).

### 3.4. Accounting for tissue pH reduced the schizophrenia–control difference

Median tissue pH was 6.37 in schizophrenia, 6.33 in bipolar I disorder and 6.57 in controls (Table 1). After adjustment for diagnosis, age, sex and PMI, one SD higher pH was associated with 0.30 SD higher F2 (95% CI 0.16 to 0.44, q = 0.00069). Among the 73 controls, 0.1 unit higher pH was associated with 0.10 SD higher projected F2 (95% CI 0.03 to 0.17; Table S3).

Adding pH to the primary model reduced the schizophrenia–control coefficient from −0.67 to −0.54 SD (95% CI −0.88 to −0.19, q = 0.0499). Its magnitude was similar after adding nuclear yield and counts per nucleus to that model (−0.56 SD, 95% CI −0.91 to −0.20, q = 0.0510). The estimate in the 127 donors with concordant, stringent PsychAD diagnostic classifications was −0.69 SD (95% CI −1.09 to −0.28, q = 0.0218). A comparison restricted to library preparation families containing multiple diagnoses was less precise. Only 40 donors in 19 such families contributed, and the schizophrenia–control estimate was −0.27 SD (95% CI −0.81 to 0.26). These analyses address different sources of variation and retain different amounts of information about diagnosis (Figure 2 and Table S2).

### 3.5. The schizophrenia–control difference varied across brain banks

The three external banks contributed 80 donors with schizophrenia and 79 controls. With the 110 corresponding HBCC donors, the analysis included 117 schizophrenia and 152 control observations (Figure 4A and Table S11). Restricting HBCC to these two groups and applying the frozen projection gave a difference of −0.66 SD (95% CI −1.01 to −0.31), close to the original three-group estimate. Sydney showed a similar difference (−0.66 SD, −1.04 to −0.28). Estimates were close to zero at Mount Sinai (−0.04 SD, −0.45 to 0.37) and McLean (+0.06 SD, −0.56 to 0.69).

**Figure 4.**
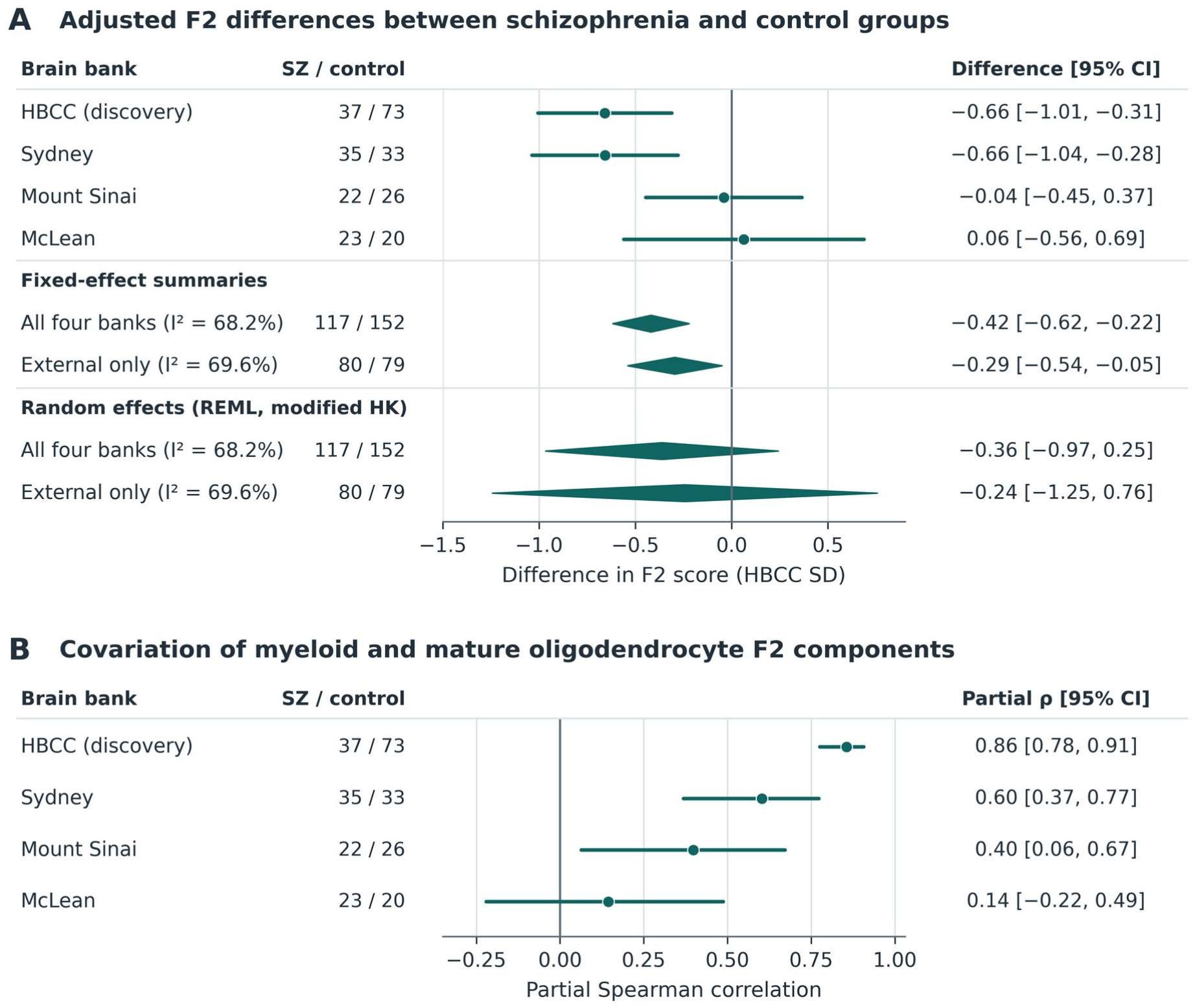
Diagnostic differences and myeloid–oligodendrocyte covariation across four prefrontal samples. (A) Schizophrenia (SZ) minus control differences in the six-class F2 score, adjusted for age at death, sex and postmortem interval. All estimates use the HBCC scale. Circles show bank estimates. Diamonds show inverse-variance fixed-effect means and random-effects means estimated by restricted maximum likelihood (REML) with modified Hartung–Knapp (HK) intervals. External estimates exclude HBCC, where F2 was selected. (B) Partial Spearman correlations between the two cell-class scores calculated from signed loadings, with additional adjustment for diagnosis. Horizontal lines in both panels show 95% intervals. Panel B uses 5,000 diagnosis-stratified bootstrap samples. Both panels exclude bipolar disorder. Tables S11–S14 and S16 give the sample definitions and sensitivity analyses.

Across the three external banks the fixed-effect mean was −0.29 SD (95% CI −0.54 to −0.05, *P* = 0.020). Omitting Sydney left −0.01 SD (−0.34 to 0.32) across the two US banks. Including HBCC with all three external banks gave −0.42 SD (−0.62 to −0.22, *P* = 0.000043). Leaving out one bank at a time gave means from −0.55 to −0.29 SD (Table S13).

Estimates varied across the four banks (*Q* = 9.42, 3 df, *P* = 0.024, I^2^ = 68.2%) and among the three external banks (I^2^ = 69.6%). The REML mean was −0.36 SD across four banks (modified Hartung–Knapp 95% CI −0.97 to 0.25) and −0.24 SD across external banks (−1.25 to 0.76). Normal intervals also included zero in both analyses (Figure 4A and Table S13).

Among the same 115 external donors with measured pH (68 in Sydney and 47 at Mount Sinai), the fixed-effect mean changed from −0.37 SD (95% CI −0.65 to −0.09) to −0.16 SD (−0.44 to 0.12) after pH adjustment and −0.01 SD (−0.31 to 0.29) after adjustment for both pH and sequencing depth. In Sydney, adding pH and RNA integrity gave −0.37 SD (−0.82 to 0.09) in the original 68 donors (Tables S12 and S16A).

### 3.6. Myeloid and oligodendrocyte components covaried in two external samples

The adjusted correlation between myeloid and mature oligodendrocyte scores was 0.86 in HBCC (95% CI 0.78 to 0.91), 0.60 in Sydney (0.37 to 0.77), 0.40 at Mount Sinai (0.06 to 0.67) and 0.14 at McLean (−0.22 to 0.49). After additional technical adjustment the estimates were 0.84, 0.76, 0.41 and 0.25, respectively (Figure 4B and Table S14).

The ranking by squared loadings differed from the ranking by contribution to the diagnostic contrast. The astrocyte term had the largest absolute point estimate in HBCC and Sydney (−0.20 and −0.27 SD). The corresponding myeloid terms were −0.16 and −0.13 SD and the mature oligodendrocyte terms were −0.11 and −0.14 SD (Table S16B).

### 3.7. Exploratory analysis of a fifth dataset

In area 46 from the Ling series, F2 was lower in 73 donors with schizophrenia than in 92 controls (−0.17 SD, 95% CI −0.30 to −0.04, *P* = 0.013). The two cell-class scores correlated across donors (adjusted ρ = 0.25, 95% CI 0.12 to 0.37). The oligodendrocyte term in the diagnostic contrast was close to zero (Table S16B). Adding this series gave a five-dataset fixed-effect mean of −0.24 SD (−0.35 to −0.13, I^2^ = 70.8%). The REML mean was −0.31 SD. Its normal interval excluded zero (−0.59 to −0.03, *P* = 0.030), whereas the modified Hartung–Knapp interval included zero (−0.72 to 0.09, *P* = 0.100). Excluding HBCC, both random-effects intervals included zero (Table S15).

## 4. Discussion

At Mount Sinai, donors with a higher myeloid score tended to have a higher mature oligodendrocyte score, even though the mean six-class F2 score was similar in schizophrenia and controls. In Sydney both the correlation and the diagnostic difference were apparent in the clinical model. These comparisons distinguish covariance across people from a difference between groups. The large squared loadings identify the two classes as prominent features of F2. They do not establish that the pair is unique, that either class drives the diagnostic difference or that schizophrenia changes the relationship between them.

The four-bank fixed-effect estimate describes the observed samples and includes the bank in which F2 was selected. The external estimate depends heavily on Sydney. The random-effects intervals allow little or no average difference across settings. With few banks, I cannot separate effects of cortical region, tissue processing and donor characteristics from sampling variability. The additional area 46 sample showed a smaller difference. Its tissue source overlaps with McLean, and inference from the five datasets depended on the interval method.

F2 correlated weakly with both SNAP projections after adjustment for diagnosis and clinical covariates. Even so, the schizophrenia–control F2 contrast shrank when both projections entered the model. The neuronal projection itself differed between groups (−0.80 complete-case SD after pH and clinical adjustment) and had a positive partial slope in the joint model. Together these accounted for most of the shift in the diagnosis coefficient. This coefficient measures a group mean contrast. It cannot determine how much disease variance the programs share or whether one precedes the other. The projections also failed to recover the positive neuron–astrocyte correlation observed by Ling et al. (2024). Subtype matching and weighted pseudobulk scoring limit physiological interpretation.

In HBCC, myeloid interferon-γ-response and oligodendrocyte translation-related transcripts tracked F2 even outside its fitted genes. Translation genes also had negative weights in myeloid cells and interferon-response genes in astrocytes (Table S5). These transcript scores cannot establish cytokine activity or protein synthesis rates. Microglia and oligodendrocytes share a transcriptional program in a prefrontal Alzheimer’s disease cohort (Jerby-Arnon and Regev, 2022), and ultrastructural changes have been observed in oligodendrocytes near microglia in schizophrenia white matter (Uranova et al., 2018). Here, relative abundance of microglia and perivascular macrophages, populations with distinct marker profiles in schizophrenia tissue (Zhu et al., 2022), or ambient neuronal RNA may influence the pooled myeloid signal. The data offer no spatial or functional measurement of myelin maintenance. The two transcript scores covaried across HBCC. The estimate within schizophrenia alone was imprecise.

Tissue pH has been associated with immune and energy-related transcripts in bulk occipital tissue from donors with schizophrenia (Miyahara et al., 2023). In HBCC, pH tracked F2 even among controls, and the adjusted diagnostic contrast remained about half an SD. In the two external banks with pH data, the mean contrast approached zero after adjustment for pH and depth. This limits attribution of the observed difference to schizophrenia. Tissue pH can reflect events around death as well as illness-related metabolism (Hagihara et al., 2018; Li et al., 2004). Adjustment could remove either confounding or illness-related variation.

Several limitations affect the interpretation. Stricter diagnostic criteria yielded a similar contrast in HBCC, but diagnoses were unevenly represented across preparation families. Medication exposure may influence transcription (Schulmann et al., 2023). Harmonized medication histories, illness duration and terminal clinical measurements were unavailable. Differences in cell annotation and tissue sampling may affect the myeloid score. The two US brainSCOPE series shared a data resource, and genotype-level overlap checks were unavailable. Subsampling assessed stability of the fitted pattern in HBCC. The external analyses tested projection of that pattern and did not independently rediscover the factor.

Mature oligodendrocytes contributed to a pattern of prefrontal expression that covaried across cell classes in several samples. The association of the overall score with schizophrenia was sensitive to the sample and covariate adjustment. A direct next test would quantify *IFITM3* and ribosomal transcripts in matched prefrontal sections while distinguishing microglia from perivascular macrophages and recording tissue pH and terminal medical history.

## Supporting information

TablesS1-6

TablesS7-10

TablesS11-S16

## Acknowledgments

I thank the donors, their families, the PsychAD, PsychENCODE and CommonMind consortia, the Ling study investigators, the Neuroscience Multi-Omic Archive and Gemma, the Harvard Brain Tissue Resource Center at McLean Hospital, the Mount Sinai/JJ Peters VA Medical Center NIH Brain and Tissue Repository and the New South Wales Brain Tissue Resource Centre. This work draws on data from the AD Knowledge Portal (doi:10.7303/9618136) and postmortem tissue provided by the NIMH-IRP Human Brain Collection Core (HBCC project ZIC MH002903). NIA grant R01AG067025 supported source data collection led by Panos Roussos and Vahram Haroutunian (Icahn School of Medicine at Mount Sinai), Steven Finkbeiner (Gladstone Institutes), and Daifeng Wang (University of Wisconsin–Madison).

## CRediT authorship contribution statement

Yusuke Iino: Conceptualization, Methodology, Software, Formal analysis, Visualization, Writing – original draft, Writing – review & editing.

## Supporting information

Supporting Tables S1–S6. Cohort characteristics, diagnostic contrasts, tissue pH associations, cell-class contributions and correlations, signed gene loadings and pathway annotation, and internal stability.

Supporting Tables S7–S10. Donor-level pathway scores, Gene Ontology annotation, projections of SNAP-n and SNAP-a, and paired analyses of the group contrast and the two glial pathway scores. The accompanying code includes projection, bootstrap, and figure reproduction instructions.

Supporting Tables S11–S14. Cross-bank samples, projected F2 contrasts and sensitivities, fixed-effect and random-effects estimates, and correlations between cell-class components.

Supporting Tables S15 and S16. Additional area 46 series, overlap checks, sensitivity to pH and sequencing depth in the same donors, and cell-class contributions to the diagnostic contrast.

Supporting Code. The HBCC archive contains the original analyses and frozen weights. The cross-bank archive contains projection and synthesis scripts, the additional area 46 analysis, aggregate estimates and code for Figure 4.

## Declaration of generative AI and AI-assisted technologies in the manuscript preparation process

I used ChatGPT (OpenAI) to assist with drafting and editing the manuscript and with analysis and figure code. I take responsibility for the content of this article.

## Funding and role of the funding sources

JSPS KAKENHI Grant Number 26K09496 and JST FOREST Grant Number JPMJFR241L supported the present study. The funding organizations provided financial support only and had no role in study design, analysis, interpretation, manuscript preparation, or the decision to submit.

## Ethics and consent

I analyzed deidentified postmortem data collected under the source studies’ consent and oversight procedures (Fullard et al., 2025, Fröhlich et al., 2024, Ling et al., 2024, and Ruzicka et al., 2024). This secondary analysis involved no new tissue collection or participant contact. I report aggregate results and deidentified plots.

## Data and code availability

HBCC expression data and donor metadata are available through the PsychAD CELLxGENE collection and the PsychAD data release. External expression and clinical data are available through PsychENCODE brainSCOPE (CMC and SZBDMulti-Seq) and GEO GSE254569. For the additional BA46 analysis I used the NeMO Broad collection (Analysis_Open files only). Source access and reuse terms apply. Supporting information includes aggregate results, code and frozen model parameters.

## Declaration of competing interest

The author declares no competing interests.

## Notes

### Competing Interest Statement

The authors have declared no competing interest.

