## Supplementary material for "Myeloid and oligodendrocyte contributions to a prefrontal expression pattern associated with schizophrenia": TablesS11-S16

### Table S11. Samples included in the cross-bank comparison

The four-bank analysis included 117 donors with schizophrenia and 152 controls. The 110 HBCC observations are a subset of the original 153 donors. The three other banks contributed 159 additional observations.

#### Donor characteristics by bank and diagnosis

| Bank | Group | n | Age in years | Male | PMI, h | pH | Nuclei |
| --- | --- | ---: | ---: | ---: | ---: | ---: | ---: |
| HBCC | SZ | 37 | 50 (25.0–75.0) | 24 | 29.00 | 6.37 | 203,540 |
| HBCC | Control | 73 | 41 (21.0–83.0) | 48 | 25.00 | 6.57 | 381,361 |
| Sydney | SZ | 35 | 54 (26.0–83.0) | 24 | 29.00 | 6.55 | 333,521 |
| Sydney | Control | 33 | 59 (32.0–82.0) | 20 | 34.00 | 6.75 | 282,377 |
| Mount Sinai | SZ | 22 | 75.5 (40.0–89.0) | 20 | 22.75 | 6.30 | 106,742 |
| Mount Sinai | Control | 26 | 79 (41.0–89.0) | 18 | 7.10 | 6.55 | 159,689 |
| McLean | SZ | 23 | 64 (22.0–89.0) | 11 | 18.50 | NA | 192,969 |
| McLean | Control | 20 | 60.5 (36.0–88.0) | 9 | 17.45 | NA | 199,349 |

SZ denotes schizophrenia. Age is the median (range). PMI is the median postmortem interval in hours. Tissue pH is the median among available observations. One Mount Sinai case lacked pH and McLean had no pH data. Counts of nuclei sum the six modeled classes. Ages recorded as 89+ were coded as 89. These included 3 cases and 5 controls at Mount Sinai and 2 cases at McLean.

#### Eligibility for the two-group analyses

| Bank | Region | Input[1] | With covariates[2] | After nuclear QC |
| --- | --- | ---: | ---: | ---: |
| HBCC | DLPFC | 42 / 75 | 42 / 75 | 37 / 73 |
| Sydney | BA11 | 35 / 33 | 35 / 33 | 35 / 33 |
| Mount Sinai | BA9, 10 or 46 | 47 / 53 | 46 / 48 | 22 / 26 |
| McLean | BA10 | 24 / 24 | 24 / 24 | 23 / 20 |

Entries give SZ / control. BA denotes Brodmann area. DLPFC denotes dorsolateral prefrontal cortex. Nuclear QC required at least 20 nuclei in each of six broad classes. Clinical adjustment used age, sex and PMI.

[1] Counts start from the eligible source rosters. HBCC retained its original age and upper-layer excitatory and astrocyte criteria. The original analysis also included 49 donors with bipolar I disorder before nuclear QC and 43 afterward. Sydney excluded major depression and bipolar disorder for this comparison. The expanded McLean roster replaced the earlier subset.

[2] Six Mount Sinai donors lacked PMI. Bank membership was used to separate samples. No genotype-level deduplication across banks was performed.

### Table S12. Projected F2 differences by brain bank

Each estimate is the adjusted difference between schizophrenia and controls in HBCC standard deviation units. Negative values indicate lower F2 in schizophrenia. The two-group analysis used the same frozen projection in all four banks.

#### A. Harmonized schizophrenia–control comparisons

| Bank | Model | n | β | SE | 95% CI | P |
| --- | --- | ---: | ---: | ---: | ---: | ---: |
| HBCC | Base | 110 | −0.658 | 0.175 | −1.006 to −0.311 | 0.0003 |
| Sydney | Base | 68 | −0.657 | 0.190 | −1.037 to −0.277 | 0.0010 |
| Mount Sinai | Base | 48 | −0.040 | 0.201 | −0.446 to 0.365 | 0.842 |
| McLean | Base | 43 | 0.063 | 0.308 | −0.561 to 0.687 | 0.839 |

#### B. Sensitivity to clinical and technical variables

| Bank | Model | n | β | SE | 95% CI | P |
| --- | --- | ---: | ---: | ---: | ---: | ---: |
| HBCC | + pH | 110 | −0.526 | 0.174 | −0.872 to −0.180 | 0.003 |
| Sydney | + pH | 68 | −0.351 | 0.197 | −0.745 to 0.042 | 0.079 |
| Sydney | + pH and RIN | 68 | −0.367 | 0.226 | −0.820 to 0.085 | 0.110 |
| Mount Sinai | pH subset[1] | 47 | −0.004 | 0.213 | −0.434 to 0.425 | 0.984 |
| Mount Sinai | + pH | 47 | 0.037 | 0.200 | −0.367 to 0.441 | 0.854 |
| HBCC | + depth | 110 | −0.639 | 0.180 | −0.996 to −0.282 | 0.0006 |
| Sydney | + depth | 68 | −0.650 | 0.215 | −1.080 to −0.220 | 0.004 |
| Mount Sinai | + depth | 48 | 0.037 | 0.195 | −0.356 to 0.430 | 0.850 |
| McLean | + depth | 43 | 0.089 | 0.450 | −0.823 to 1.001 | 0.844 |
| Mount Sinai | Exact age[2] | 40 | −0.093 | 0.267 | −0.635 to 0.448 | 0.728 |
| McLean | Exact age[2] | 41 | 0.112 | 0.330 | −0.557 to 0.782 | 0.736 |

The base model included diagnosis, age, sex and PMI. Standard errors use HC3 and confidence intervals use residual t quantiles. RIN denotes RNA integrity number. Depth adds log total nuclei and log mean UMIs per nucleus. [1] Base model in donors with pH. [2] Excludes ages reported as 89+.

#### C. Original three-group analyses for comparison

| Bank | Model | n | β | SE | 95% CI | P |
| --- | --- | ---: | ---: | ---: | ---: | ---: |
| HBCC | Original | 153 | −0.671 | 0.177 | −1.020 to −0.321 | 0.0002 |
| Sydney | Original | 72 | −0.650 | 0.192 | −1.034 to −0.267 | 0.001 |
| McLean (earlier) | Original | 56 | −0.048 | 0.347 | −0.744 to 0.648 | 0.890 |

These models included bipolar disorder as a separate indicator. HBCC used native F2 scores. Sydney included 35 cases, 4 bipolar donors and 33 controls. The earlier McLean analysis included 18 cases, 20 bipolar donors and 18 controls and used ages 21–83, at least 50 astrocyte nuclei and PMI rounded to tenths of an hour. Both earlier external analyses preceded the expanded four-bank comparison. The overlapping McLean estimates were never pooled together.

### Table S13. Estimates under alternative synthesis models

The fixed-effect estimate summarizes the observed samples using inverse-variance weights. The four-bank analysis includes HBCC, where F2 was selected. The external analysis omits HBCC. Intervals condition on the fitted score and exclude uncertainty from factor selection.

#### A. Fixed-effect and random-effects models

| Banks | Model | $\beta$ | 95% CI | P | $\tau^2$ |
| --- | --- | ---: | ---: | ---: | ---: |
| All four | Fixed effect | −0.419 | −0.619 to −0.218 | 0.000043 | — |
| All four | REML, normal | −0.361 | −0.733 to 0.010 | 0.0564 | 0.097 |
| All four | REML, modified HK | −0.361 | −0.968 to 0.245 | 0.1543 | 0.097 |
| External | Fixed effect | −0.294 | −0.541 to −0.047 | 0.0196 | — |
| External | REML, normal | −0.243 | −0.699 to 0.214 | 0.2974 | 0.110 |
| External | REML, modified HK | −0.243 | −1.245 to 0.760 | 0.4068 | 0.110 |

REML denotes restricted maximum likelihood. Modified Hartung–Knapp (HK) intervals use $k - 1$ degrees of freedom and a variance multiplier of at least one. $\tau^2$ is the estimated between-bank variance in squared HBCC SD units. All tests are two-sided and nominal.

#### B. Heterogeneity

| Banks | k | n | Q | df | P for Q | $I^2$ |
| --- | ---: | ---: | ---: | ---: | ---: | ---: |
| All four | 4 | 269 | 9.42 | 3 | 0.024 | 68.2% |
| External | 3 | 159 | 6.58 | 2 | 0.037 | 69.6% |

#### C. Leave-one-bank-out fixed-effect estimates

| Starting set | Omitted bank | n | $\beta$ | 95% CI | P |
| --- | --- | ---: | ---: | ---: | ---: |
| All four | HBCC | 159 | −0.294 | −0.541 to −0.047 | 0.020 |
| All four | Sydney | 201 | −0.321 | −0.559 to −0.083 | 0.008 |
| All four | Mount Sinai | 221 | −0.551 | −0.784 to −0.318 | $<0.0001$ |
| All four | McLean | 226 | −0.478 | −0.691 to −0.266 | $<0.0001$ |
| External | Sydney | 91 | −0.009 | −0.340 to 0.321 | 0.955 |
| External | Mount Sinai | 111 | −0.459 | −0.776 to −0.141 | 0.005 |
| External | McLean | 116 | −0.366 | −0.637 to −0.095 | 0.008 |

The first row of panel C is the external-only estimate in panel A. Omitting Sydney from the external set leaves Mount Sinai and McLean. Estimates for the two remaining US banks are consistent with little average difference.

### Table S14. Covariation of the two leading F2 components

For each donor I calculated the signed loading-weighted myeloid and mature oligodendrocyte components of F2. Each partial Spearman correlation describes variation across donors, after adjustment for diagnosis and covariates. Samples match Figure 4B.

#### A. Adjustment for diagnosis, age, sex and PMI

| Bank | n | Partial $\rho$ | 95% bootstrap CI |
| --- | ---: | ---: | ---: |
| HBCC | 110 | 0.856 | 0.776 to 0.907 |
| Sydney | 68 | 0.603 | 0.369 to 0.774 |
| Mount Sinai | 48 | 0.398 | 0.064 to 0.672 |
| McLean | 43 | 0.144 | −0.220 to 0.488 |

#### B. Additional adjustment for technical variables

| Bank | n | Partial $\rho$ | 95% bootstrap CI |
| --- | ---: | ---: | ---: |
| HBCC | 110 | 0.842 | 0.753 to 0.901 |
| Sydney | 68 | 0.760 | 0.571 to 0.864 |
| Mount Sinai | 47 | 0.411 | 0.023 to 0.712 |
| McLean | 43 | 0.247 | −0.194 to 0.614 |

Intervals are the 2.5th and 97.5th percentiles across 5,000 diagnosis-stratified bootstrap samples. Ranks and covariate adjustment were recomputed within each sample. The fitted coefficients were held fixed. Small differences between intervals for identical point estimates in the accompanying files reflect different random seeds.

#### Technical covariates and sample definitions

Both cell classes contributed log-transformed nuclear yield and mean UMIs per nucleus. The models also included pH in HBCC and Mount Sinai, and pH and RIN in Sydney. One Mount Sinai donor lacked pH. McLean had no comparable tissue-quality measures.

HBCC combined microglia and perivascular macrophages. External analyses used the annotated microglial class. The four-bank analysis omitted bipolar disorder. This explains the difference between the HBCC correlation in panel A and the three-group correlation in Figure 2.

#### Scope of inference

The component scores use genes in the fitted factor. The separate interferon-$\gamma$-response and translation-related readouts in Table S10 exclude those genes and describe the HBCC sample. The correlations shown here do not test differences in coupling by diagnosis or direct cellular communication.

### Table S15. Exploratory analysis of a fifth dataset

The Ling et al. (2024) area 46 series and McLean area 10 series both draw on the Harvard Brain Tissue Resource Center. This analysis followed the four-bank comparison. The fifth dataset does not represent a fifth independent bank.

#### A. Sample definition and projection

The NeMO Broad metadata listed 191 donors, of whom 180 had six-class pseudobulk data. Gemma lists 11 possible shared donors with SZBDMulti-Seq. I excluded the 9 present in the 180-donor expression matrices. Five additional donors lacked PMI and one had fewer than 20 nuclei in a class. The remaining 73 cases and 92 controls had median ages of 62 and 66 years. Genotype-based deduplication was unavailable.

I used the Analysis_Open BA46 count matrices, assigned polydendrocytes to the precursor class and mapped 24 unambiguous previous HGNC symbols. Each class matched 1,694–1,700 of 1,706 genes. Unmatched features contributed zero after centering. The projection used each class’s total counts as the denominator and preserved the HBCC scale.

| Projection or adjustment | $\beta$ | SE | 95% CI | P |
| --- | ---: | ---: | ---: | ---: |
| Mapped symbols | −0.166 | 0.066 | −0.297 to −0.036 | 0.013 |
| Literal symbol matches only | −0.163 | 0.065 | −0.292 to −0.034 | 0.013 |
| Nuclear transcript totals[1] | −0.165 | 0.066 | −0.295 to −0.035 | 0.013 |
| Additional depth adjustment | −0.151 | 0.065 | −0.278 to −0.023 | 0.021 |

[1] The sensitivity model used transcript totals from nuclear metadata. Clinical models included age, sex and PMI. The myeloid–oligodendrocyte correlation adjusted for diagnosis and clinical covariates was 0.251 (95% bootstrap CI 0.120 to 0.373). With depth adjustment it was 0.271 (0.128 to 0.401).

#### B. Sensitivity to inclusion of HBCC and McLean

| Included series | Model | $\beta$ | 95% CI | P |
| --- | --- | ---: | ---: | ---: |
| All five | Fixed effect | −0.240 | −0.349 to −0.132 | $<0.0001$ |
| All five | REML, normal | −0.312 | −0.594 to −0.030 | 0.030 |
| All five | REML, mod. HK | −0.312 | −0.719 to 0.095 | 0.100 |
| Omit McLean | Fixed effect | −0.251 | −0.361 to −0.140 | $<0.0001$ |
| Omit McLean | REML, normal | −0.367 | −0.674 to −0.060 | 0.019 |
| Omit McLean | REML, mod. HK | −0.367 | −0.871 to 0.137 | 0.103 |
| Omit HBCC | Fixed effect | −0.194 | −0.309 to −0.079 | 0.0009 |
| Omit HBCC | REML, normal | −0.223 | −0.506 to 0.060 | 0.122 |
| Omit HBCC | REML, mod. HK | −0.223 | −0.696 to 0.250 | 0.230 |
| Omit both | Fixed effect | −0.203 | −0.320 to −0.087 | 0.0006 |
| Omit both | REML, normal | −0.274 | −0.608 to 0.059 | 0.107 |
| Omit both | REML, mod. HK | −0.274 | −1.038 to 0.490 | 0.263 |

All rows include the Ling series. Omit both excludes HBCC and the McLean area 10 sample. The five-series analysis included 434 observations (190 cases, 244 controls). $I^2$ was 70.8%. Synthesis assumes independent sampling conditional on the fitted model. See Table S13 for interval methods.

The overlap list is available from Gemma (https://gemma.msl.ubc.ca/rest/v2/datasets/51180). The NeMO Broad collection identifier is nemo:dat-djf3v1i.

### Table S16. Sensitivity to tissue quality and contributions to the diagnostic contrast

Both analyses are exploratory. Estimates are schizophrenia minus control differences in HBCC standard deviation units. The clinical model adjusts for age at death, sex and postmortem interval.

#### A. Fixed-effect estimates in the same donors across adjustment models

| Model | External $\beta$ | 95% CI | With HBCC $\beta$ | 95% CI |
| --- | ---: | ---: | ---: | ---: |
| Clinical | −0.367 | −0.645 to −0.089 | −0.483 | −0.699 to −0.267 |
| Clinical + pH | −0.160 | −0.435 to 0.115 | −0.304 | −0.518 to −0.090 |
| Clinical + depth | −0.269 | −0.553 to 0.016 | −0.415 | −0.636 to −0.193 |
| Clinical + pH + depth | −0.008 | −0.305 to 0.289 | −0.220 | −0.450 to 0.009 |

External includes Sydney (68) and Mount Sinai (47), for a total of 115 donors with pH measurements. Adding HBCC (110) gives 225 donors. One Mount Sinai case lacked pH. McLean and the additional area 46 series had no comparable pH data.

Depth includes log total nuclei and log mean UMIs per nucleus across all six classes. I recomputed inverse-variance weights in each model using bank-specific HC3 standard errors. These intervals use normal quantiles. The differences between rows reflect changes in both the estimated coefficients and their weights.

#### B. Additive contributions to the six-class F2 contrast

| Projection term | HBCC | Sydney | Mount Sinai | McLean | Ling |
| --- | ---: | ---: | ---: | ---: | ---: |
| Excitatory neurons | −0.067 | −0.028 | 0.018 | −0.057 | −0.017 |
| Inhibitory neurons | −0.061 | −0.044 | −0.006 | −0.017 | −0.020 |
| Astrocytes | −0.200 | −0.266 | −0.014 | −0.064 | −0.052 |
| Mature oligodendrocytes | −0.109 | −0.138 | 0.036 | 0.139 | 0.002 |
| Oligodendrocyte precursors | −0.064 | −0.048 | 0.031 | −0.037 | −0.019 |
| Myeloid cells | −0.158 | −0.132 | −0.105 | 0.099 | −0.061 |
| Six-class F2 | −0.658 | −0.657 | −0.040 | 0.063 | −0.166 |

The clinical model uses all eligible cases and controls from each sample (110, 68, 48, 43 and 165 donors, respectively). Panel B includes the Mount Sinai donor without pH. Ling refers to the exploratory area 46 series described in Table S15.

I used the fixed HBCC projection coefficients to calculate the contribution of each cell class to each donor’s F2 score. Within each sample I regressed all six terms separately on the same predictors. The estimated contributions sum to the F2 contrast before rounding. Their standard errors are correlated. These terms differ from the squared loading shares in Table S4 and the signed loading scores in Table S14.

The nominal 95% intervals for the mature oligodendrocyte term were HBCC (−0.219 to 0.001), Sydney (−0.298 to 0.021), Mount Sinai (−0.051 to 0.122), McLean (−0.053 to 0.330), Ling (−0.020 to 0.025). The supporting code includes estimates, standard errors and intervals for every term. No test of differences between cell classes was performed.
